# Maintenance of Macrophage Tropism During Acute Infection of Rhesus Macaques by Macrophage-Tropic SHIV-AD8

**DOI:** 10.64898/2026.12.15.774228

**Authors:** Grace Marshall, Michael Rameen Moezpoor, Elizaveta Rodionova, Mark Sharkey, Jose M. Martinez-Navio, Mario Stevenson

**Affiliations:** Department of Microbiology and Immunology, Miller School of Medicine, University of Miami, Miami, FL, 33136; Department of Medicine, Miller School of Medicine, University of Miami, Miami, FL 33136; Department of Pathology and Laboratory Medicine, Miller School of Medicine, University of Miami, Miami, FL, 33136

## Abstract

During HIV infection, ongoing viral replication and host selective pressures drive rapid evolution of viral phenotypes. Macrophage-tropic (M-tropic) HIV-1 variants are distinguished by their ability to efficiently utilize low levels of surface CD4, enabling infection of macrophages and other cells with limited CD4 expression.

Highly M-tropic variants are frequently associated with tissue compartments such as the central nervous system, although M-tropic viruses can also be detected in blood and other tissues. Whether macrophage tropism is maintained during acute infection, when rapid viral expansion may favor variants optimized for replication in CD4+ T cells, remains unclear.

To determine the stability of the M-tropic phenotype during acute, *in vivo* replication, three Indian-origin rhesus macaques were infected with the highly M-tropic SHIV-AD8. Plasma virus was sampled at 2 and 4 weeks after infection, and env genes were recovered by single-genome amplification (SGA). Plasma-derived Envs were incorporated into infectious molecular clones to generate libraries of chimeric viruses representing the evolving viral populations. Env function was assessed using a quantitative fusogenicity assay that measures entry into target cells expressing high or low densities of CD4, thereby distinguishing overall Env entry efficiency from the ability to utilize limiting CD4.

Acute-phase Envs exhibited maintained entry efficiency for low CD4 targets, relative to the parental SHIV-AD8 Env, indicating that macrophage-associated low-CD4 entry phenotype remained remarkably stable. The overwhelming majority of acute-phase variants retained the M-tropic phenotype of the parental virus, with no significant population-level loss of tropism. Interestingly, clonal analysis identified rare variants with reduced macrophage-associated entry, demonstrating that increased entry efficiency on CD4-rich target cells can evolve without a corresponding shift toward a T-tropic phenotype.

These findings demonstrate that macrophage tropism is a stable Env phenotype during acute SHIV-AD8 infection and is not rapidly displaced by selection for non-M-tropic variants. The preservation of efficient low-CD4 usage despite ongoing Env evolution suggests that macrophage tropism can coexist with, and may be maintained independently of, selection for enhanced viral entry fitness during early replication *in vivo*.

## Introduction

Human immunodeficiency virus type 1 (HIV-1) exhibits extensive genetic and phenotypic diversity generated by error-prone replication and shaped by strong selective pressures within the host. The viral envelope glycoprotein (Env) is a major target of these pressures and the principal viral determinant of cellular entry. Env evolution can alter receptor engagement, fusion efficiency, neutralization sensitivity, and cellular tropism, allowing viral populations to adapt to changing cellular and immunologic environments.^1-4^ Studies of transmitted and early HIV-1 infection have demonstrated that Env diversification begins rapidly following infection and can generate viral lineages with distinct functional properties.^5,6^ Single-genome amplification (SGA) has been particularly valuable for resolving this diversity by permitting individual env sequences to be recovered directly from plasma while minimizing recombination, template resampling, and polymerase-associated artifacts associated with bulk amplification.^7^

The acute phase of infection provides a particularly stringent environment in which to examine the evolution of Env function. Rapid viral expansion occurs predominantly within activated CD4+ T-cell populations during a period of largely unchecked replication, before robust adaptive immune responses are fully established, and is accompanied by changing target-cell availability and the progressive emergence of innate and adaptive antiviral responses.^8-10^ Env variants that enhance viral entry or replication within abundant CD4+ T-cell targets could therefore rapidly acquire a selective advantage. Whether this early selection also alters access to less abundant cellular targets, particularly macrophages, remains poorly understood.

Although most circulating CCR5-using (R5) HIV-1 variants preferentially target CD4+ T cells, a subset acquires the ability to efficiently enter macrophages and other cells expressing relatively low levels of surface CD4.

Importantly, CCR5 usage and macrophage tropism are distinct properties: R5 viruses can vary by several orders of magnitude in their capacity to infect macrophages despite using the same coreceptor.^14-17^ Macrophage-tropic (M-tropic) Envs are distinguished principally by their ability to efficiently utilize low-density CD4 and frequently exhibit increased sensitivity to soluble CD4, reflecting altered Env-CD4 engagement and accessibility of the CD4-binding site. Studies using primary macrophages and cells engineered to express defined CD4 densities have therefore established efficient utilization of limiting CD4 as a defining feature of the M-tropic phenotype.^15-18^ Consistent with this mechanism, structural and functional studies from the Clapham laboratory demonstrated that highly M-tropic R5 Env trimers bind CD4 with high affinity, whereas the CD4-binding site of non-M-tropic, T-tropic R5 Envs is comparatively occluded.^19^

The distribution of these phenotypes in vivo suggests that macrophage tropism is subject to strong compartment-specific selection. Highly M-tropic variants are particularly enriched within the central nervous system (CNS), where macrophages and microglia express substantially less CD4 than peripheral CD4+ T cells. Studies of brain-derived HIV-1 Envs have consistently demonstrated enhanced macrophage entry and utilization of low-density CD4 compared with Envs recovered from lymphoid tissues.^20-23^ In contrast, non-M-tropic R5 variants predominate in immune tissues even during advanced disease, suggesting that the highly M-tropic phenotype is not generally selected during replication in the CD4-rich lymphoid compartment. Studies from Clapham and colleagues further showed that macrophage tropism and other Env adaptations can evolve independently and proposed that the predominance of non-M-tropic R5 Envs in immune tissue reflects distinct selective pressures operating in lymphoid and macrophage-rich compartments.^19^

These observations raise the possibility that acquisition or maintenance of the M-tropic phenotype imposes a selective cost during replication in the predominantly T-cell environment of acute infection. However, the nature of such a cost remains unresolved. Notably, Clapham and colleagues directly tested whether non-M-tropic R5 Envs have an entry advantage in primary CD4+ T cells and found that they do not: highly M-tropic Envs entered primary CD4+ T cells at least as efficiently as non-M-tropic R5 Envs.^19^ Thus, the relative scarcity of highly M-tropic viruses in lymphoid tissues cannot be explained simply by impaired entry into CD4+ T cells.

Instead, M-tropism may be associated with other fitness costs in vivo, including consequences of increased CD4-binding-site exposure, altered Env conformational dynamics, or enhanced susceptibility to antibody-mediated selection. Alternatively, efficient utilization of low-density CD4 may be retained without compromising replication in CD4-rich T cells. Distinguishing between these possibilities requires determining whether a highly M-tropic virus introduced into an intact host remains M-tropic during the intense replication and selection accompanying acute infection.

SHIV-AD8 provides a particularly useful experimental system in which to address this question. SHIV-AD8 is a pathogenic, CCR5-tropic SHIV carrying an HIV-1 Env derived from the macrophage-tropic ADA strain. It establishes robust systemic infection in rhesus macaques, with high acute viremia followed by sustained replication and progressive CD4+ T-cell depletion.^11-13^ The parental virus is strongly M-tropic and efficiently utilizes low levels of CD4, yet during acute infection it replicates extensively in a host environment dominated by susceptible CD4+ T cells. SHIV-AD8 infection therefore creates a direct in vivo test of the stability of macrophage tropism: if M-tropism carries a fitness disadvantage during systemic replication, acute infection should provide strong selective pressure for the emergence and expansion of variants with reduced macrophage tropism and enhanced adaptation to CD4-rich T cells. Conversely, preservation of M-tropism would indicate that efficient low-CD4 usage is compatible with viral adaptation and expansion in the T-cell compartment.

In this study, we tested these alternatives by examining the functional evolution of SHIV-AD8 Env during acute infection in three rhesus macaques. Plasma env sequences recovered by SGA at Weeks 2 and 4 post-infection were incorporated into an otherwise isogenic HIV-1 molecular clone, allowing the entry phenotypes of individual circulating variants to be compared directly with the parental Env. We assessed general Env-mediated entry efficiency on CD4-rich target cells together with macrophage-associated entry and low-CD4 utilization. We further characterized a rare Env variant that retained efficient entry into CD4-rich cells but exhibited markedly reduced macrophage-associated entry. This experimental design allowed us to directly determine whether the intense selective environment of acute infection drives an M-tropic virus toward a T-tropic phenotype, or whether macrophage tropism remains stable despite ongoing Env evolution and selection for enhanced entry fitness.

## Results

### Experimental design for assessing changes in tropism during acute SHIV Infection

To define the evolution of Env entry function during acute infection, three rhesus macaques (r17015, r17067, and r17081) were inoculated with macrophage-tropic SHIV-AD8 (see experimental design in **Fig. 1A**). All animals exhibited rapid viral expansion, with peak measured plasma viral loads of 10^7–10^8 SHIV RNA copies/mL at Week 2, followed by a decline toward early setpoint levels of 10^5–10^7 copies/mL by Week 4 (**Fig. 1B**). Single-genome amplification (SGA) was used to recover 2.3-kb *env* sequences from plasma collected at Weeks 2 and 4. Individual *env* amplicons were cloned into the pLAI backbone, generating libraries of 61–83 functional chimeric Env clones per animal and time point for analysis in an isogenic viral background (**Fig. 1C; Table 1**).

**Table 1.** Plasma viral loads and numbers of recombinant Env clones obtained from rhesus macaques during acute SHIV AD8 infection. Plasma samples were collected from rhesus macaques r17081, r17067, and r17015 at Weeks 2 and 4 post-infection. Viral loads at the analyzed time points and the corresponding numbers of recombinant Env clones generated from each sample are shown.

| **Sample ID** | **Time Point** | **Sample Type** | **Viral Load** | **# of Recombinant Clones** |
|---|---|---|---|---|
| r17081 | Week 2 | Plasma | 10,000,000 | 82 |
| r17081 | Week 4 | Plasma | 800,000 | 61 |
| r17067 | Week 2 | Plasma | 90,000,000 | 83 |
| r17067 | Week 4 | Plasma | 200,000 | 73 |
| r17015 | Week 2 | Plasma | 200,000,000 | 76 |
| r17015 | Week 4 | Plasma | 70,000,000 | 71 |

**Figure 1.**
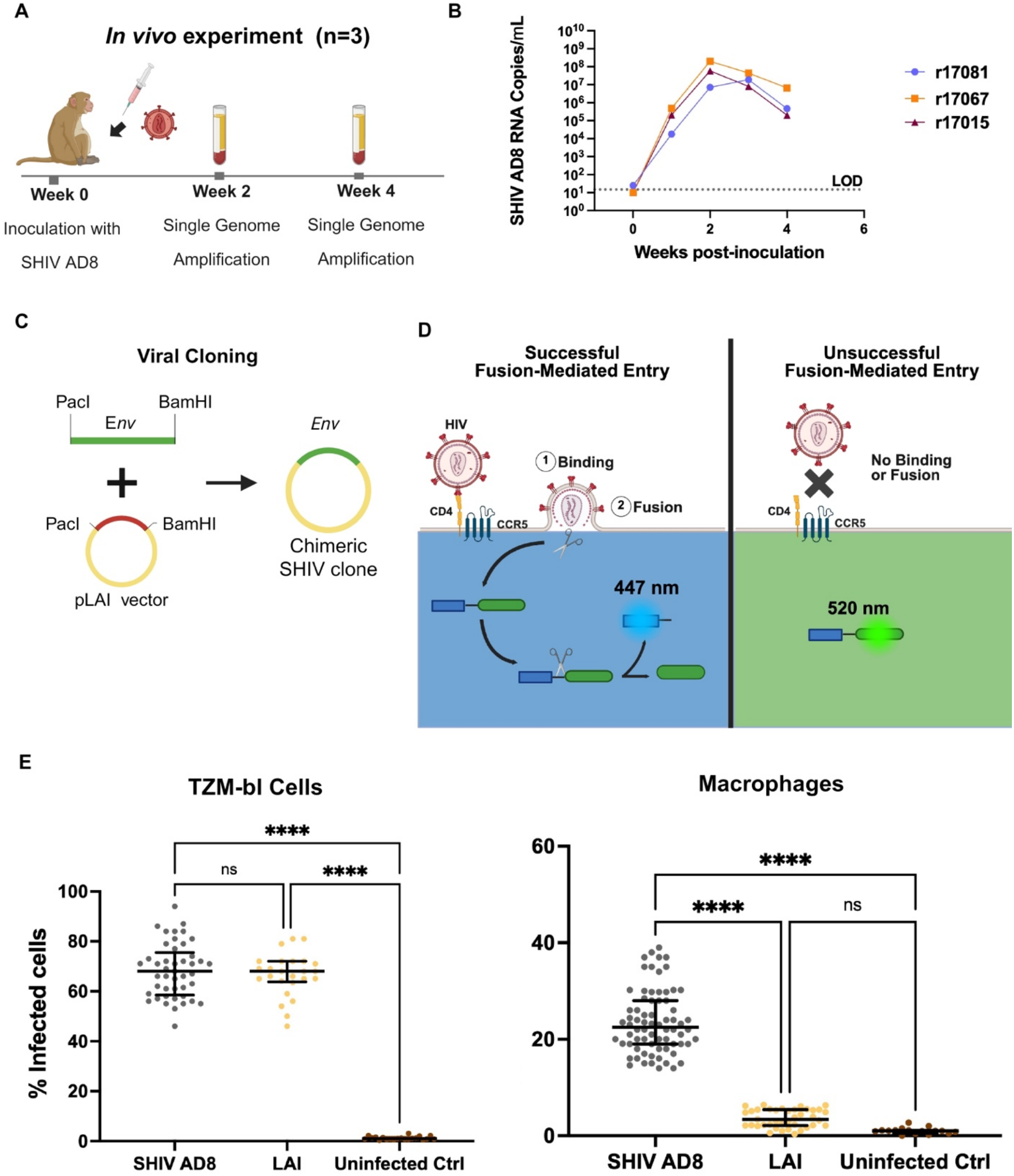
Experimental workflow, viral entry mechanics, and *in vivo* replication kinetics of SHIV AD8. **A. Schematic experimental workflow and chimeric construct generation**. Three Indian-origin rhesus macaques (n = 3; r17015, r17067, r17081) were inoculated intravenously with macrophage-tropic SHIV AD8 at Week 0. Single-genome amplification (SGA) was performed on longitudinal plasma viral RNA sampled at Weeks 2 and 4 post-inoculation. Isolated full-length *env* amplicons were cloned into a T-tropic pLAIΔenv backbone vector using *Pac*I and *Bam*HI restriction sites to derive libraries of chimeric infectious molecular clones. **B. Longitudinal plasma viral dynamics**. Plasma viral loads (SHIV AD8 RNA copies/mL) across 4 weeks post-inoculation in macaques r17015, r17067, and r17081 quantified by RT-qPCR on a log_10_ scale. All animals exhibited rapid replication kinetics, establishing peak viremia at Week 2 (10^7^–10^8^ copies/mL) before resolving toward early setpoint levels at Week 4 (10^5^–10^7^ copies/mL). Horizontal dashed line indicates the assay limit of detection (LOD = 15 copies/mL). Baseline measurements at Week 0 were below LOD. **C. Chimeric viral cloning strategy**. Schematic representation of full-length *env* cassette insertion into the pLAI vector. **D. Proposed model for fusion-mediated viral entry and enzymatic reporter cleavage**. Env-mediated binding to target cell surface receptors (CD4 and CCR5) induces conformational changes driving viral-host membrane fusion (left). Virion-packaged BlaM-Vpr entry delivers β-lactamase into the cytoplasm, cleaving CCF2-AM dye and shifting fluorescence emission from green (520 nm) to blue (447 nm). Disrupted binding or non-fusogenic Envs fail to mediate fusion, maintaining uncleaved green fluorescence (right). **E. Assay control validation in TZM-bl cells and primary macrophages**. Quantification of fusion efficiency (% infected cells) across assay controls. In high-CD4 TZM-bl reporter cells (left), parental SHIV AD8 and T-tropic control LAI demonstrate equivalent, high entry efficiency (P > 0.05), while uninfected controls show minimal background. In primary monocyte-derived macrophages (right), M-tropic SHIV AD8 maintains robust entry, whereas T-tropic LAI and uninfected controls exhibit restricted baseline entry (****P < 0.0001, Kruskal-Wallis test with Dunn’s post-hoc test).

Env-mediated fusion was quantified using a modified BlaM-Vpr/CCF2-AM fusion assay in which productive fusion resulted in a shift from green to blue fluorescence, whereas cells without detectable fusion remained green (**Fig. 1D**). We first validated the assay using CD4-rich TZM-bl cells and primary monocyte-derived macrophages (MDMs), which express substantially lower levels of surface CD4 (**Fig. 1E**). In TZM-bl cells, the parental SHIV-AD8 inoculum and T-tropic HIV-1 LAI control exhibited similarly high fusion efficiencies (median ∼68–70% fused cells; P > 0.05), whereas uninfected controls (uninfected cells) showed negligible background activity (P < 0.0001; **Fig. 1E, left**). In contrast, a clear tropism-dependent difference emerged in MDMs: SHIV-AD8 retained robust fusion activity (∼22% median fusion), whereas T-tropic LAI exhibited minimal fusion comparable to the uninfected control (P < 0.0001; **Fig. 1E, right**). Thus, while SHIV-AD8 and LAI entered CD4-rich target cells with comparable efficiency, only SHIV-AD8 efficiently entered low-CD4 macrophages.

These results establish the dynamic range of the fusion assay and validate its ability to distinguish general Env entry efficiency from the low-CD4 entry phenotype characteristic of macrophage tropism.

### Assessing SHIV-AD8 tropism longitudinally in high CD4 targets

Microscopic visualization of the BlaM-Vpr/CCF2-AM assay confirmed robust green-to-blue fluorescence shifts following fusion for representative longitudinal Env clones and positive controls (**Fig. 2A**). To account for inter-assay variability while preserving clone-level differences, entry efficiency was analyzed both as raw fusion percentages (**Fig. 2B**) and after normalization to the parental SHIV-AD8 inoculum assayed on the same plate (**Fig. 2C**). For normalized analyses, the entry efficiency of each clone was divided by the mean of five replicate parental SHIV-AD8 measurements included in the corresponding assay. Individual parental measurements were retained in the raw dataset, whereas their mean defined the normalization reference.

**Figure 2.**
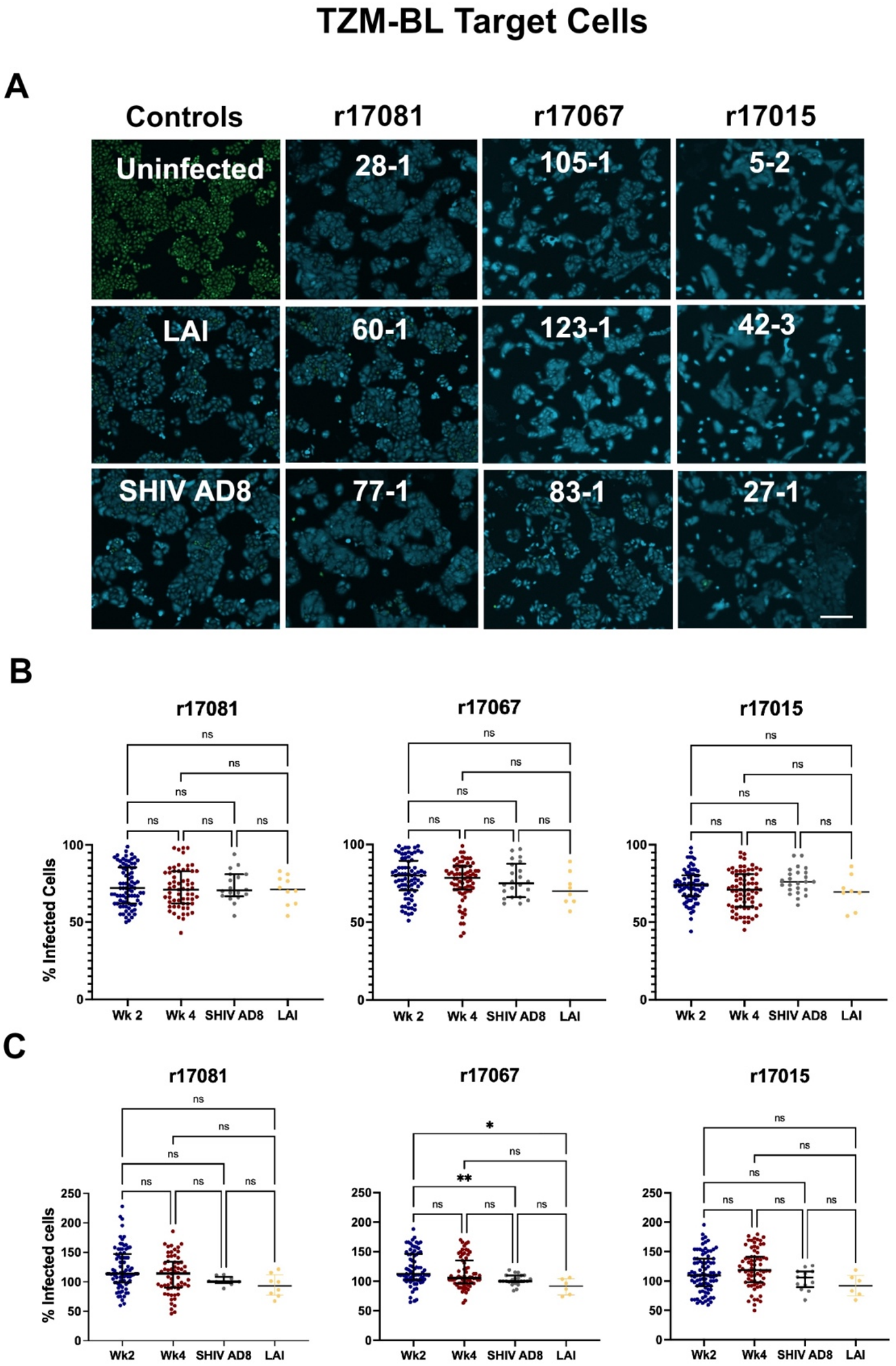
Rapid optimization of chimeric viral envelope entry efficiency in TZM-bl cells. **A. Representative micrographs of modified CCF2-AM TZM-bl fusion assays**. Micrographs display representative field images showing green (unfused) to blue (fused) fluorescence emission shifts following β-lactamase-Vpr virion delivery and intracellular substrate cleavage. The numbers depicted in white on the images denote the clone number assigned to the macaque-derived envelope. **B. Raw viral entry efficiency across individual clonal isolates**. Unnormalized percent fusion across single-genome derived Env clones isolated from animals r17015, r17067, and r17081 at Week 2 and Week 4 post-infection compared with parental SHIV AD8 stock and T-tropic control LAI. Horizontal lines denote timepoint medians with interquartile ranges (IQR). Pairwise comparisons across groups showed no significant differences in raw unnormalized values due to assay run-to-run variance (P > 0.05, Kruskal-Wallis test with Dunn’s post-hoc test). **C. Normalized entry efficiency relative to parental SHIV AD8**. Entry kinetics normalized to the inoculating strain (SHIV AD8 = 100%) to account for inter-assay variability. Data points represent individual chimeric clones; horizontal bars denote medians ± IQR. Pairwise comparisons across timepoints were evaluated using a Kruskal-Wallis test with Dunn’s post-hoc multiple comparisons (*P < 0.05, P < 0.01). Rapid and durably elevated entry efficiency was observed across all animals by Week 2.

Following normalization, entry efficiency differed significantly among the parental, Week 2, and Week 4 groups for all three animals (r17015: H(2) = 6.606, P = 0.0368; r17067: H(2) = 16.97, P = 0.0002; r17081: H(2) = 6.196, P = 0.0451; Kruskal-Wallis test). However, Dunn’s post-hoc comparisons demonstrated that the increase relative to parental SHIV-AD8 reached statistical significance only for r17067 at Week 2 (P = 0.0023; **Fig. 2C**). The remaining animals exhibited directional increases that did not reach significance, including r17015 at Week 4 (P = 0.0783) and r17081 at Week 2 (P = 0.1720). In r17067, entry efficiency also trended higher at Week 2 than Week 4 (P = 0.0517), whereas Week 4 did not differ significantly from parental SHIV-AD8 (P = 0.2756). Entry by the prototype T-tropic HIV-1 LAI control remained consistent across assays and was comparable to that of parental SHIV-AD8 in CD4-rich TZM-bl cells (**Fig. 2B, C**).

Analysis of the unnormalized data revealed greater clone-to-clone and inter-assay variability (**Fig. 2B**). Although the raw data showed entry patterns broadly consistent with those observed after normalization, pairwise differences between the parental and acute-phase groups did not reach statistical significance (P > 0.05 for all animals). The stronger resolution obtained after normalization indicates that plate-to-plate variation in baseline fusion efficiency can obscure relatively modest differences among Env populations.

Together, these analyses indicate that while acute SHIV-AD8 infection can select for or enrich Env variants with increased entry efficiency into CD4-rich target cells, this was not consistent across the three macaques.

### Macrophage Tropism Is Preserved During Acute SHIV-AD8 Infection

Having observed no consistent or significant alterations in tropism for high CD4 targets in acute SHIV-AD8, we next asked whether this adaptation was accompanied by loss of the macrophage-tropic (M-tropic) phenotype of parental SHIV-AD8. Because primary monocyte-derived macrophages (MDMs) express substantially lower levels of surface CD4 than CD4-rich target cells, efficient macrophage entry provides a functional measure of an Env’s capacity to utilize limiting CD4.

Macrophage fusion was assessed across longitudinal Env panels using primary human MDMs (**Fig. 3A–C**). Microscopic analysis demonstrated robust fusion by parental SHIV-AD8 and representative acute-phase Env clones, whereas minimal fusion was observed with the T-tropic HIV-1 LAI control or in uninfected cells (**Fig. 3A**). The dynamic range of the assay was confirmed using these benchmark viruses: parental M-tropic SHIV-AD8 produced ∼20–25% fusion in MDMs, whereas LAI exhibited minimal entry (P < 0.0001; Kruskal-Wallis with Dunn’s post-hoc test; **Fig. 3B**).

**Figure 3.**
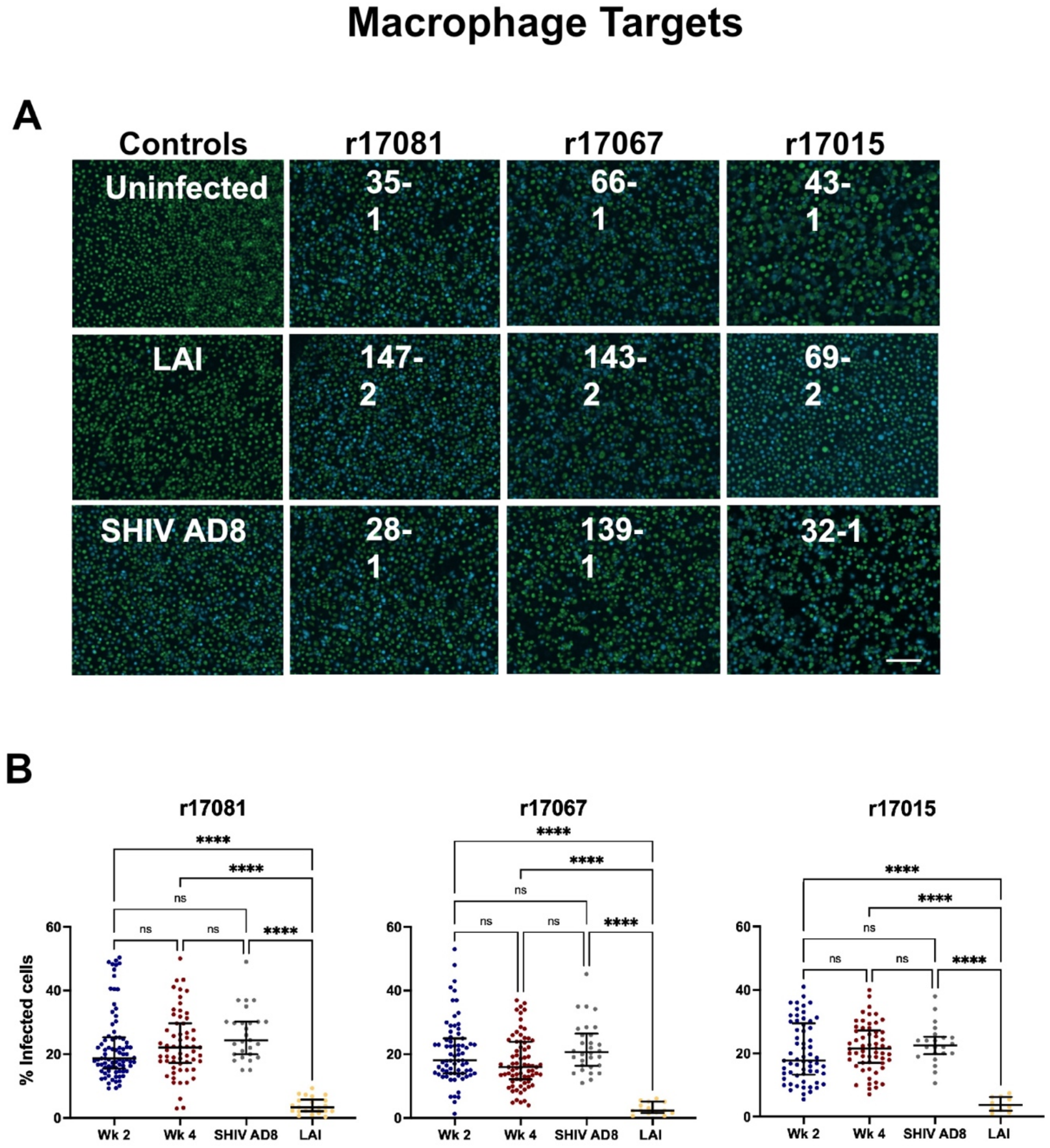
Robust maintenance of macrophage fusogenicity and characterization of a non-fusogenic outlier variant. **A. Microscopic visualization of macrophage fusion**. Micrographs display representative field images of primary monocyte-derived macrophages (MDMs) following infection with reference control strains (Uninfected, T-tropic LAI, parental M-tropic SHIV-AD8) or longitudinal plasma-derived chimeric Env clones isolated from rhesus macaques r17081, r17067, and r17015 as indicated with numbers. Cleavage of virion-delivered CCF2-AM dye shifts intracellular fluorescence emission from green (unfused) to blue (fused). **B. Durability of macrophage tropism across longitudinal clones**. Single-cycle fusion efficiency (% infected cells) in primary MDMs across plasma-derived Env clones isolated at Week 2 and Week 4 post-infection compared with parental SHIV-AD8 and T-tropic control LAI. Horizontal lines represent medians with interquartile ranges (IQR). Longitudinal clones across all three animals maintained high macrophage fusogenicity comparable to the parental SHIV-AD8 stock (P > 0.05 for all Week 2 and Week 4 comparisons vs. SHIV-AD8). Entry of all macaque clones and parental SHIV-AD8 was significantly higher than the non-macrophage-tropic LAI control (****P < 0.0001, Kruskal-Wallis test with Dunn’s post-hoc multiple comparisons).

In contrast to the increases in entry efficiency observed in CD4-rich TZM-bl cells, macrophage entry remained remarkably stable throughout acute infection (**Fig. 3C**). Across all three animals, neither Week 2 nor Week 4 Env populations differed significantly in macrophage fusogenicity from parental SHIV-AD8 (all P > 0.05), while retaining substantially greater macrophage entry than T-tropic LAI (P < 0.0001). Pairwise comparisons with parental SHIV-AD8 confirmed preservation of macrophage entry in r17015 (Week 2, P = 0.7760; Week 4, P > 0.9999), r17067 (Week 2, P > 0.9999; Week 4, P = 0.0819), and r17081 (Week 2, P = 0.0906; Week 4, P = 0.6667) (**Fig. 3C**). Moreover, macrophage entry did not differ significantly between Weeks 2 and 4 in any animal (r17015, P > 0.9999; r17067, P = 0.3650; r17081, P > 0.9999).

Thus, despite evidence for occasional selection of Env variants with enhanced entry efficiency into CD4-rich target cells, the M-tropic phenotype of SHIV-AD8 was maintained throughout acute infection. These findings indicate that adaptation toward enhanced T-cell entry does not require a corresponding loss of macrophage entry and suggest that efficient utilization of low-density CD4 can be preserved during rapid viral evolution *in vivo*.

### A Rare Acute-Phase Env Variant Loses Macrophage Tropism While Retaining Efficient Entry into CD4-Rich Cells

Across the acute-phase Env libraries, the M-tropic phenotype was preserved in nearly all clones. However, functional screening identified a rare outlier, clone 57-1, isolated from macaque r17081 at Week 4 post-infection. Despite maintaining robust entry into CD4-rich TZM-bl cells comparable to parental SHIV-AD8 and other M-tropic clones, 57-1 exhibited markedly reduced fusion with primary macrophages (**Fig. 4A, B**). Thus, clone 57-1 demonstrated a selective loss of macrophage entry without a corresponding loss of overall Env-mediated entry competence. Because the inoculating SHIV-AD8 stock was not characterized by single-genome amplification at comparable depth, it remains unclear whether clone 57-1 arose de novo during infection or represented the expansion of a pre-existing minority variant.

**Figure 4.**
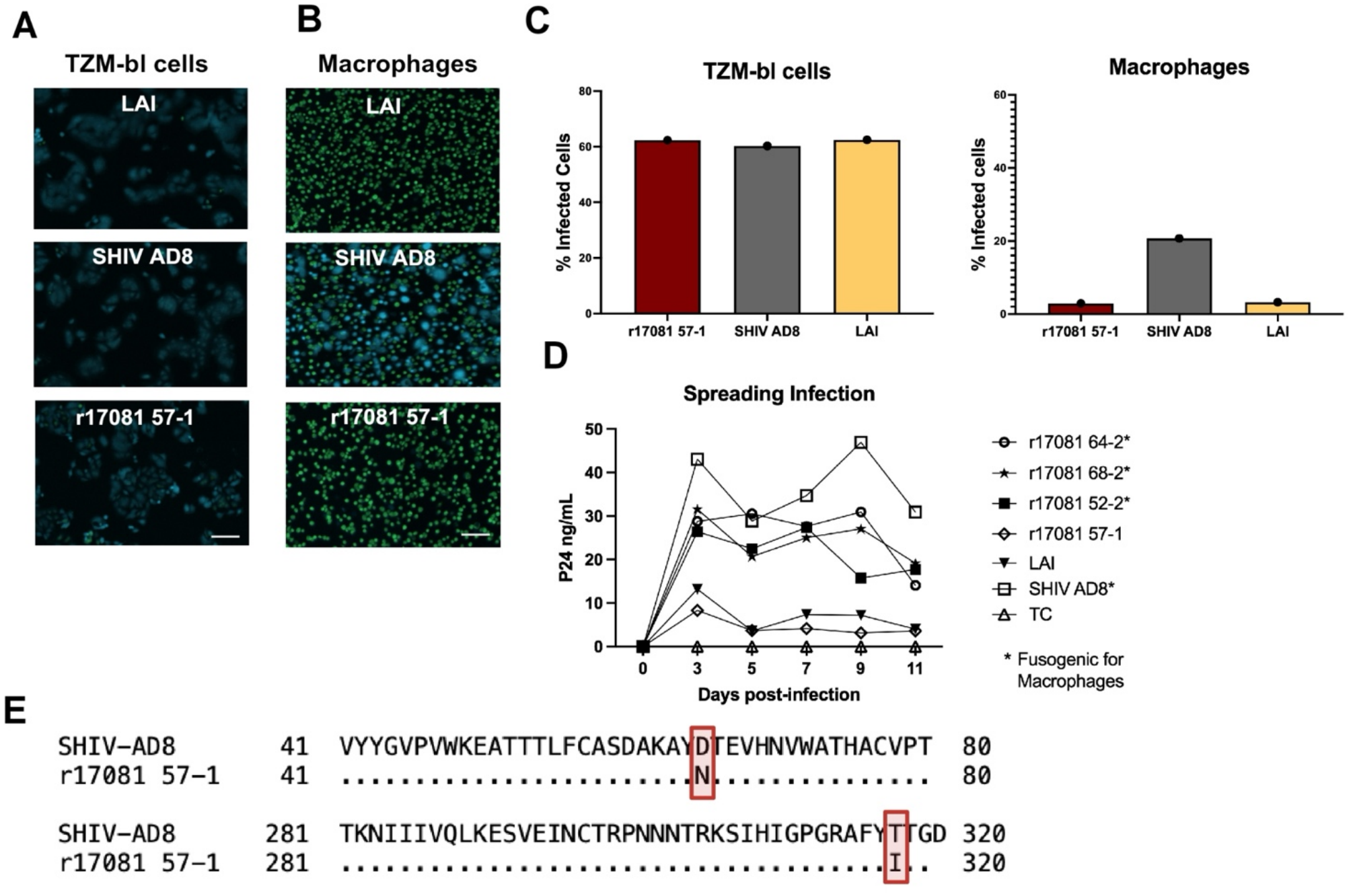
Selective loss of macrophage tropism in acute variant r17081 57–1 mapped to discrete envelope point mutations. **A. Microscopic visualization of viral fusion in high-CD4 TZM-bl reporter cells**. Representative field images displaying CCF2-AM fluorescence shifts following infection with reference control strains (T-tropic LAI, parental M-tropic SHIV-AD8) or Week 4 acute variant r17081 57–1. Variant r17081 57–1 retains robust, high-level fusion (blue fluorescence) equivalent to parental M-tropic and T-tropic controls. Scale bar = 100 µm. **B. Microscopic visualization of viral fusion in low-CD4 primary macrophages**. Representative field images of primary monocyte-derived macrophages (MDMs). Variant r17081 57–1 completely fails to undergo fusion (retaining green fluorescence), mirroring non-macrophage-tropic control LAI, whereas parental SHIV-AD8 displays robust macrophage fusion. Scale bar = 100 µm. **C. Quantitative single-cycle fusion efficiency on target cell populations**. Quantification of entry efficiency (% infected cells) in high-CD4 TZM-bl cells (left) and low-CD4 primary MDMs (right). Data points represent independent replicates; bars denote medians ± IQR. Variant r17081 57–1 maintains high-level entry on TZM-bl cells but exhibits a severe loss of low-density CD4 utilization in primary MDMs comparable to control LAI. **D. Spreading infection kinetics in primary macrophages**. Longitudinal p24 antigen production over multi-day kinetics following a spreading infection of primary MDM cultures. **E. Amino acid sequence alignment of variant r17081 57–1**. Amino acid alignment against the parental SHIV-AD8 sequence. Dots (.) indicate identical residues. Highlights (red outline) identify two discrete non-synonymous point mutations unique to clone 57–1: an aspartic acid-to-asparagine substitution at position 65 (D65N) in the C1 domain, and a threonine-to-isoleucine substitution at position 319 (T319I) in the V3 loop.

To determine whether this phenotype extended beyond single-cycle fusion, clone 57-1 was evaluated in spreading infection assays in primary monocyte-derived macrophages (MDMs) alongside representative M-tropic clones (r17081 68-2, r17081 64-2 and r17081 52-2) and the non-M-tropic HIV-1 LAI control (**Fig. 4C**). M-tropic Envs supported sustained productive infection, as demonstrated by increasing p24 production over time. In contrast, clone 57-1 failed to establish productive infection and exhibited replication kinetics comparable to LAI (**Fig. 4D**). These findings confirm that the reduced macrophage fusogenicity of 57-1 represents a functional loss of macrophage tropism rather than a generalized defect in Env entry.

The emergence of this rare non-M-tropic variant within an otherwise highly conserved M-tropic population provided an opportunity to identify Env changes potentially associated with loss of macrophage entry.

Sequence comparison with parental SHIV-AD8 identified two nonsynonymous substitutions unique to clone 57-1: D71N within the C1 domain and T319I within the V3 loop (**Fig. 4E**). These substitutions represent candidate determinants of the altered entry phenotype and provide a basis for defining the Env features that distinguish efficient entry into CD4-rich targets from macrophage tropism.

Although macrophage tropism was remarkably stable during acute SHIV-AD8 infection, rare variants lacking macrophage tropism while retaining efficient entry into CD4-rich target cells emerged. This provides direct evidence that these two Env properties can evolve independently and identifies candidate substitutions that may contribute to the transition from an M-tropic toward a T-tropic phenotype.

## Discussion

Whether adaptation during acute infection imposes a trade-off between viral entry efficiency and macrophage tropism remains an important question in HIV pathogenesis. HIV-1 Env variants differ substantially in their ability to utilize limiting levels of CD4, a defining feature of macrophage tropism.^15–18,23,24^ M-tropic R5 Envs can engage low-density CD4 more efficiently than non-M-tropic R5 Envs, reflecting differences in CD4 binding and/or accessibility of the CD4-binding site.^24,25^ These observations raise the possibility that adaptation for efficient replication in CD4-rich T cells could occur at the expense of macrophage entry. Our findings argue that such a trade-off is not obligatory during acute SHIV-AD8 infection.

Longitudinal analysis of single-genome-derived Envs from three SHIV-AD8-infected rhesus macaques revealed evidence for increased entry efficiency into CD4-rich target cells during acute infection, although the magnitude and statistical support varied among animals. Importantly, this change was **not accompanied by a population-level loss of macrophage tropism**. Week 2 and Week 4 Envs retained macrophage fusogenicity comparable to parental SHIV-AD8 in all three animals. Thus, enhanced entry into CD4-rich cells can evolve while preserving the low-CD4 utilization required for macrophage entry. These findings support a model in which general entry efficiency and macrophage tropism represent related but separable Env properties rather than opposing phenotypes constrained by an obligatory fitness trade-off.

Preservation of macrophage tropism during systemic viral expansion may have implications for viral dissemination and persistence. Macrophages and microglia can harbor HIV in tissues, including within the CNS, and recent studies have demonstrated persistent and compartmentalized viral populations in brain microglia and intestinal myeloid cells during suppressive ART.^26–28^ Maintenance of low-CD4 entry competence could therefore preserve the capacity of circulating virus to access myeloid cells as appropriate tissue environments are encountered. Our analysis, however, was restricted to plasma-derived Envs and does not establish whether these variants seeded macrophage or microglial populations *in vivo*.

These findings also support the utility of SHIV-AD8 for studying macrophage-associated viral phenotypes. Because SHIV-AD8 contains an Env derived from macrophage-tropic HIV-1 ADA yet replicates extensively in CD4+ T cells, a potential concern is that rapid replication in T-cell-rich environments could select against its ancestral M-tropic phenotype. We observed no significant loss of macrophage-associated entry during the first four weeks of infection. Thus, even during intense acute viral expansion, the circulating Env population remained predominantly M-tropic, supporting SHIV-AD8 as a model for investigating the biological consequences of macrophage tropism *in vivo*.

The mechanisms underlying increased entry into CD4-rich cells without loss of macrophage tropism remain to be defined. Acute-phase changes could influence Env conformation, receptor engagement, processing, or incorporation into virions.^29,30^ Producer-cell effects may also contribute, as HIV/SIV particles generated by different cell populations can differ in Env glycosylation, infectivity, and neutralization sensitivity.^31–33^ However, these considerations should be interpreted cautiously in the present study because plasma-derived *env* sequences were reconstructed in a common isogenic viral backbone. Consequently, the phenotypic differences among reconstructed clones primarily reflect Env sequence variation rather than the cellular origin of the plasma virions themselves. Defining the specific Env changes responsible for enhanced acute-phase entry will require targeted mutagenesis and biochemical analysis.

Against the striking population-level stability of M-tropism, clone 57-1 provided a rare and informative exception. This Week 4 variant retained efficient entry into CD4-rich cells but exhibited markedly impaired fusion and productive infection of primary macrophages. Clone 57-1 therefore demonstrates directly that **macrophage tropism can be lost without compromising entry into high-CD4 target cells**, further supporting functional separation of these Env properties. Sequence analysis identified only two nonsynonymous substitutions unique to 57-1: D71N in C1 and T319I in V3. Both regions could plausibly influence Env conformation or receptor-dependent fusion, and individual gp120 substitutions have previously been shown to alter CD4 utilization and macrophage tropism.^29,34–36^ However, the contribution of D71N and T319I cannot be inferred from association alone. Introduction and reversion of these substitutions individually and in combination will be required to determine whether either is sufficient for the 57-1 phenotype. Their identification nevertheless provides a focused genetic framework for defining how macrophage entry can be selectively lost while high-CD4 entry is preserved.

Several limitations warrant consideration. First, only three rhesus macaques were studied. Although 61–83 Env clones were analyzed per animal and time point, these clones represent within-animal viral diversity and are not independent biological replicates. Larger cohorts will be required to determine the generality and inter-animal variability of the observed phenotypes. Second, analysis was limited to plasma-derived viruses at Weeks 2 and 4 and therefore does not address Env evolution within the CNS, gut, lymphoid tissues, or other myeloid-rich tissue compartments. Moreover, because the inoculating SHIV-AD8 stock was not characterized by SGA at comparable depth, we cannot distinguish de novo mutations from expansion of minority variants already present in the inoculum. Our findings therefore describe changes in the circulating Env population rather than proving de novo evolution.

Additional limitations relate to the functional assays. BlaM-Vpr/CCF2-AM measures membrane fusion rather than overall replicative fitness, although the macrophage spreading-infection experiments provide complementary evidence for productive infection. Macrophage entry also serves as a functional surrogate for efficient utilization of limiting CD4 but does not directly quantify CD4-binding affinity or the receptor-density threshold required for entry. Finally, human monocyte-derived macrophages were used to evaluate Envs recovered from rhesus macaques. Although this provides a standardized primary-cell assay, studies using rhesus macrophages and other tissue-relevant myeloid populations will be important for confirming these phenotypes.

In summary, macrophage tropism was remarkably stable during acute SHIV-AD8 infection along with Env-mediated entry into CD4-rich target cells in our study. The rare emergence of clone 57-1 demonstrates that loss of macrophage tropism can occur without compromising high-CD4 entry, but the absence of widespread expansion of such variants argues against strong early selection away from the M-tropic phenotype. Together, these findings challenge a simple fitness trade-off between T-cell adaptation and macrophage tropism and demonstrate that efficient entry into CD4-rich T cells and low-CD4 macrophages can coexist during early viral evolution *in vivo*.

## Materials and Methods

### Animals and Viral Inoculation

Three adult Indian-origin rhesus macaques (*Macaca mulatta*; animals r17081, r17067, and r17015) were inoculated intravenously with a pathogenic, macrophage-tropic (M-tropic) SHIV-AD8 viral stock generated by transient transfection. SHIV-AD8 is a clonal isolate originally derived from the tier 2 HIV-1 ADA molecular clone and adapted for efficient replication in rhesus monkeys. ^11^ All animal procedures were reviewed and approved by the University of Miami Institutional Animal Care and Use Committee (IACUC) under protocol number [G006199]. Macaques were housed and maintained in accordance with the Guide for the Care and Use of Laboratory Animals and institutional animal-care guidelines. EDTA-anticoagulated blood samples were collected at baseline (week 0) prior to infection, and longitudinally during acute infection at weeks 1, 2, 3 and 4 post-inoculation. Plasma was isolated by centrifugation and stored at -80°C until viral RNA extraction.

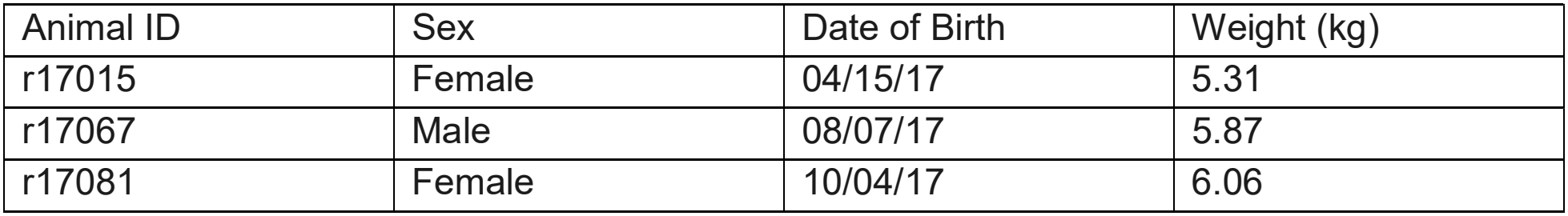

### Viral RNA Isolation and Single Genome Amplification (SGA)

To evaluate the *in vivo* quasispecies diversity without introducing PCR-induced artificial recombination or nucleotide misincorporation,^6^ Single Genome Amplification (SGA) was performed as previously described:

#### 1. cDNA Synthesis

Viral RNA was extracted from 140µL of plasma using the QIAamp Viral RNA Mini Kit (Qiagen) and reverse transcribed into cDNA using SuperScript III Reverse Transcriptase (Invitrogen) with the HIV-1-specific reverse primer EnvB3R (5’-TTGCTACTTGTGATTGCTCCATGT-3’).

#### 2. Endpoint Dilution

cDNA was endpoint-diluted in 96-well plates to achieve <30% positive PCR reactions. According to Poisson distribution statistics, a dilution yielding <30% positive amplicons ensure that >80% of positive wells originate from a single viral cDNA template molecule.

#### 3. Nested PCR

Single-template cDNA was amplified using a high-fidelity nested PCR protocol spanning the full-length env gene (∼2.3 kb). Amplification was performed using Platinum Taq DNA Polymerase High Fidelity (Invitrogen). Amplicons were visualized on 1% agarose gels to confirm size and purity. The primers utilized include:

- SHIVenvout/f TGTGGACCATAGTATTCATAGAATATAGGA
- SHIVenvout/r AAGCGGTGGTAGCTGAAGAG
- SHIVpac/f AATAGACAGGTTAATTAATAGGATAGCAGAA
- SHIVbam/r TGTCAAGGATCCACCCACTAAT

### Construction of Chimeric Infectious Molecular Clones

To evaluate the functional entry kinetics and cellular tropism of individual plasma-derived env variants on an isogenic genetic background, env amplicons were cloned into a modified HIV-1 molecular clone backbone.

- **Vector Backbone:** The 2.3 kb SGA-derived env amplicons were digested with restriction enzymes PacI and BamHI and directionally ligated into a modified, T-tropic HIV-1 LAI backbone (pLAIΔ*env)* containing matching PacI/BamHI cloning sites.
- **Transformation & Cloning:** Ligated products were transformed into competent *Escherichia coli* (Stbl3 cells; Invitrogen) and screened by restriction digest to verify intact insertion. Between 61 and 83 functional chimeric clone constructs were successfully recovered per macaque across the week 2 and week 4 timepoints.

### Cell Lines and Primary Cell Isolation

- **HEK 293T Cells:** Human embryonic kidney 293T cells were cultured in Dulbecco’s Modified Eagle Medium (DMEM; Gibco) supplemented with 10% fetal bovine serum (FBS), 100 U/mL penicillin, and 100 µg/mL streptomycin at 37°C in a 5% CO_2_ humidified incubator.
- **TZM-bl Cells:** TZM-bl reporter cells (expressing high surface levels of CD4, CCR5, and CXCR4) were maintained in complete DMEM.
- **Primary Human Monocyte-Derived Macrophages (MDMs):** Peripheral blood mononuclear cells (PBMCs) were isolated from three healthy HIV-1-seronegative blood donors using magnetic particles from the EasySep Human Monocyte CD14+ without CD16 depletion Enrichment kit (StemCell Technologies). Monocytes were then differentiated in DMEM supplemented with 10% heat-inactivated human serum (Sera Care Life Sciences), 2 mM L-glutamine (Gibco), 10 μg/mL gentamicin (Sigma-Aldrich), and 12.5 ng/mL M-CSF (R&D Systems) and cultured for 7 d at 37 °C with 5% CO_2_ to allow differentiation to macrophage.

### Virion Generation and Vpr-beta-Lactamase (BlaM-Vpr) Fusion Assays

Viral entry efficiency and macrophage fusogenicity were quantified using a modified Vpr-beta-lactamase (BlaM-Vpr) enzymatic fusion assay^18^:

#### 1. Pseudovirus Transfection

HEK 293T cells were co-transfected with 1.4 μg of plasma-derived recombinant envelopes, 0.24 μg of BlaM-Vpr plasmid, and 5 μL FuGENE 6 (Promega) in Opti-MEM (Sigma). Supernatants containing BlaM-Vpr-loaded chimeric virions were harvested 48 hours post-transfection, filtered through a .45µm filter, and quantified by RT-qPCR. Viral input for the following fusion assays were normalized by RT-qPCR genome copies.

#### 2. TZM-bl Fusion Assay (Global Infectivity)

TZM-bl reporter cells (1×10^4^ cells/well) were incubated with RT-qPCR-normalized viral supernatants for 2 hours at 37°C. Cells were subsequently washed and loaded with CCF2-AM dye substrate (Invitrogen) for 2 hours at room temperature. Virion fusion delivers BlaM-Vpr into the cytoplasm, where it cleaves intracellular CCF2-AM, resulting in a fluorescence emission shift from green (520nm) to blue (447nm). The percentage of blue-fluorescing cells was quantified via ImageXpress PICO Automated Cell Imaging System to determine viral entry efficiency. Five separate parental SHIV AD8 virus preparations were included in each fusion assay to provide an assay-matched reference for comparison with the Week 2 and Week 4 Env clones. This approach allowed parental and test-virus fusion measurements to be evaluated under the same assay conditions.

#### 3. Primary Macrophage Fusogenicity Assay (M-Tropism)

Differentiated primary MDMs from 3 independent donors were infected with normalized viral stocks. Fusion percentages were calculated for each clone in the 3 donors, and an average was taken. Following CCF2-AM loading, macrophage fusion efficiency was quantified by ImageXpress PICO Automated Cell Imaging System. Cells capable of achieving fusion at low surface CD4 density were categorized as macrophage-fusogenic. Parental SHIV AD8 transfection stock (week 0) served as the positive M-tropic control, and pLAI served as the T-tropic control.

### Statistical Analysis

Data were analyzed using GraphPad Prism (v11.0.0). Because clone infectivity data did not meet assumptions of normal distribution, non-parametric statistics were applied. Env clone-level fusion measurements were compared among parental SHIV AD8, Week 2, and Week 4 groups using the Kruskal–Wallis test, followed by Dunn’s multiple-comparisons test when the overall test was significant. Analyses were performed separately for each macaque to evaluate changes in the distribution of fusion phenotypes among sampled Env variants over time. Individual Env clones were treated as observational units because each clone represents a genetically distinct viral Env variant. Statistical comparisons were interpreted as differences among the sampled clone populations rather than independent animal-level estimates. When overall significance (P < 0.05) was detected, Dunn’s post-hoc test was applied to adjust for multiple comparisons. Data are presented as medians with interquartile ranges (IQR). All tests were two-tailed, and adjusted P-values <0.05 were considered statistically significant (*P < 0.05, **P < 0.01, ***P < 0.001, ****P < 0.0001).

## Data availability

The SHIV-AD8 envelope (env) sequence corresponding to isolate 57-1 has been deposited in the GenBank database under accession number QB514697. All other data supporting the findings of this study are available within the article and its Supplementary Information. Additional information and data are available from the corresponding author upon reasonable request.

## ACKNOWLEDGMENTS

This research was supported by the Miami Center for AIDS Research (CFAR) at the University of Miami Miller School of Medicine of the National Institutes of Health under award number P30AI1073961, which is supported by the following NIH Co-Funding and Participating Institutes and Centers: NIAID, NCI, NICHD, NHLBI, NIDA, NIMHD, NIA, NIDDK, NIDCR, NIMH, NINR, NIGMS, and OD as well as grants R01MH116701,

R01DK131533, R01MH128022-01, R01DA058437 to MS from the National Institutes of Health. This study was also supported by pilot funds awarded by the HIV/AIDS and Emerging Infectious Diseases Institute (HEIDI) at the University of Miami (to J. Martinez-Navio) through the State of Florida Funding Initiative sponsored by the State of Florida, Department of Health (award contract #CODMR to M. Stevenson). In addition, we gratefully acknowledge the rhesus macaques whose participation made this research possible. We recognize the animals’ contribution to advancing our understanding of HIV pathogenesis and are committed to the highest standards of animal care and welfare.

